# Symbiosis shaped the genome and transcriptome of a highly ant associated Australian lycaenid, *Jalmenus evagoras*

**DOI:** 10.64898/2026.12.09.771998

**Authors:** Trey J. Scott, Richard A. Rabideau Childers, Galen J. L. Tiong, Yolanda Y. Huang, Julianne N. Peláez, Mark A. Cornwall, Sarah D. Kocher, Marianne Espeland, Naomi E. Pierce

## Abstract

Symbiotic interactions can affect partner physiology and evolution. One case is found between the larvae of lycaenid butterflies and ants. In this symbiosis, ants act as guards for caterpillars in exchange for nutritious secretions. When lycaenid caterpillars are not tended by ants, they often experience changes to their growth and development. Understanding these changes due to ant association at the genetic level has been limited by a lack of genomic resources. To bridge this gap, we generated a chromosome-scale genome assembly for the ecological model lycaenid, *Jalmenus evagoras*. We used RNA sequencing to characterize changes in gene expression patterns between caterpillars reared with and without ants. We found that caterpillars reared with ants had higher expression of genes involved in development and gene regulation relative to caterpillars reared without ants. To characterize how ant association more broadly has affected selection on differentially expressed genes, we tested for relaxed selection in lineages that have lost overt ant association and found that differentially expressed genes show more relaxed selection than background genes. Moreover, species that no longer have symbioses with ants have fewer binding sites for *broad*, a key developmental transcription factor. Our results show that symbiosis with ants has shaped lycaenid physiology and evolution and suggests specific pathways for further study.

## Introduction

Symbiotic interactions have wide-ranging effects on partner physiology and evolution (A. Chen et al., 2025; Gaboriau et al., 2025; Hammer, 2023; Rubin & Moreau, 2016; Schär et al., 2018; Scott, 2026). For example, in the association between cnidaria and dinoflagellates, host cnidaria shift gene expression of lipid metabolism and cell signaling genes depending on whether they are with or without symbionts (Rodriguez-Lanetty et al., 2006). Genes that are differentially expressed between symbiotic and non-symbiotic states are likely undergoing selection related to the symbiosis (Yang et al., 2015). Thus, understanding physiological responses to symbiosis at the level of gene expression can illuminate the evolutionary pressures underlying symbiotic interactions.

A fascinating symbiosis exists between larvae (caterpillars) in the butterfly family Lycaenidae and ants. Of the more than 5,000 species of lycaenids, about 70% associate with ants as caterpillars (Pierce et al., 2002; Pierce & Dankowicz, 2022b, 2022a). Ant association in lycaenids is highly variable along the mutualism-parasitism continuum (Cottrell, 1984; Espeland et al., 2023; Kaliszewska et al., 2015; Pierce, 1995; Pierce et al., 2002). Some lycaenid species fall more on the side of mutualism, where caterpillars provide nutritious secretions from specialized organs in exchange for protection (Daniels et al., 2005; Fiedler & Maschwitz, 1988; Pierce et al., 1987; Pierce & Mead, 1981). Other lycaenid species exploit ants, even going so far as to invade ant nests and feed on ant brood (Cottrell, 1984; Espeland et al., 2023; Pierce, 1995;

Thomas & Wardlaw, 1992). Even putatively mutualistic interactions may involve manipulation, as secretions from a “mutualist” have been found to affect dopamine levels in the brains of tending ants (Hojo et al., 2015). Interactions between caterpillars and ants also vary in their specificity. Some lycaenid species are tended by a single species of ants while others can be tended by multiple ant genera (Fiedler, 2021). Lycaenid species also vary in how much they depend on ants for survival. This dependency can range from facultative interactions, where caterpillars can survive without ants, to obligate interactions, where caterpillars do not survive without ants in nature (Pierce & Dankowicz, 2022a). Often, lycaenid species that are highly obligate are highly specialized while facultative species are generalists.

Most lycaenid caterpillars benefit from their symbiosis with ants by gaining protection from predators and parasitoids. This has been best studied in the Australian endemic species *Jalmenus evagoras* (Axén & Pierce, 1998; Baylis & Pierce, 1991; Kitching, 1983; Pierce et al., 1987; Pierce & Nash, 1999). *J. evagoras* caterpillars are highly ant associated and are often tended by a single species of ant such as *Iridomyrmex mayri* (Pohl et al., 2016), though across their range they have been recorded interacting with at least a dozen different species mostly in the genus *Iridomyrmex* (Eastwood & Fraser, 1999). *J. evagoras* receives enormous fitness benefits from its association with ants: when ants are prevented from tending caterpillars, caterpillar mortality can be close to 100% while when ants are tending, mortality drops to around 20% (Pierce et al., 1987; Pierce & Nash, 1999). Other lycaenid species also benefit by gaining protection from their association with ants (Cushman et al., 1994; Hill et al., 2022; Pierce & Easteal, 1986; Pierce & Mead, 1981).

Lycaenid caterpillars have several adaptations that are involved in their symbiosis with ants (Fiedler, 1991; Malicky, 1970; Pierce et al., 2002; Pierce & Dankowicz, 2022a). All larvae that have been examined have single celled pore cupola organs scattered across their bodies that appear to diffuse ant aggression (Dupont et al., 2016; Fiedler et al., 1996; Malicky, 1969; Pierce, 1984). These organs are thought to release chemicals that subdue their ant attendants, which may explain how even putatively non-ant associated lycaenid caterpillars tend to not be attacked by ants (Pierce & Dankowicz, 2022b). Two other organs, the ‘dorsal nectary organ’ and ‘tentacle organs,’ are located on the caterpillar’s abdomen on the 7^th^ and 8^th^ segments, respectively. The dorsal nectary organ secretes nutritious substances for ants (Daniels et al., 2005; Fiedler & Maschwitz, 1988; Hojo et al., 2008, 2015; Mizuta et al., 2023) while the tentacle organs appear to be involved in signaling with ants (Fiedler, 2024; Fiedler & Maschwitz, 1987). In addition to these organs, lycaenid caterpillars (and sometimes pupae) also have stridulatory organs that are involved in acoustic communication with ants (Barbero et al., 2009; De Gregorio et al., 2026; Devries, 1991; Hölldobler & Kwapich, 2022; Pierce & Nash, 1999; Travassos & Pierce, 2000).

Many lycaenid caterpillars have a physiological response to ants. For example, in *J. evagoras*, tending by ants affects how quickly caterpillars develop; when caterpillars are reared with ants they pupate faster, pupate at smaller sizes, and result in smaller adults (Pierce et al., 1987). This difference in developmental time may be due in part to larvae using some of their resources to generate secretions for ants, as larvae do not appear to compensate by eating more or having higher digestive efficiency when they are with ants (Baylis & Pierce, n.d.). Developmental consequences due to ant tending have been found across lycaenid species more generally (Cushman et al., 1994; Fiedler & Hölldobler, 1992; Fiedler & Saam, 1994; Fraser et al., 2001; Mizuno et al., 2019; Robbins, 1991; Trager et al., 2013; Wagner, 1994). However, the magnitude and direction of this ant tending effect does not appear to be consistent across species. For example, in *Arawacus lincoides*, ant tending actually slows development by almost a day (Robbins, 1991), although in this study, ants were not allowed to forage and return to the nest. Overall, the widespread effect of ants on developmental time suggests that caterpillars possess a developmental toolkit that relies in part on their symbiosis with ants.

It is unclear whether changing developmental time due to being tended by ants is adaptive. Developmental changes could result from lost benefits provided by tending ants or could represent a case of “evolutionary addiction,” where caterpillars have evolved to rely on their ant symbionts and malfunction when ants are absent (Hammer, 2023). The evolutionary consequences of symbiosis with ants on lycaenids more generally are an open question. Population level analyses have not found that ants have an obvious effect on divergence in *J. evagoras* (Costa et al., 1996; Eastwood et al., 2006). However, lycaenids appear to have higher rates of protein coding evolution than other butterflies (Pellissier et al., 2017) and across species, ant specialization is associated with higher divergence (Schär et al., 2018). Thus, there is emerging evidence that ant association has had important evolutionary consequences, but studies with better resolution are needed.

Whole-genome sequencing of lycaenid butterflies provides a powerful tool to investigate how symbiosis with ants has shaped lycaenid physiology and evolution. While whole genome sequencing of lycaenid butterflies has largely lagged behind that of other butterflies (Cong et al., 2016; Ellis et al., 2021), more lycaenid genomes are being sequenced with projects like the Darwin Tree of Life and Project Psyche (The Darwin Tree of Life Project Consortium et al., 2022; Wright et al., 2025). Newly sequenced genomes can be combined with transcriptomics to identify symbiosis genes and to characterize evolutionary patterns. Here, we assemble a chromosome-scale reference genome for the model species *Jalmenus evagoras* and show that ant association affects caterpillar gene expression. We then test for how differentially expressed genes have been shaped by ant association using comparative genomics.

## Methods

### Insect rearing and ant treatments

Larvae of *Jalmenus evagoras* used in the ant treatment experiment were reared from eggs collected from Ebor, New South Wales, Queensland, Australia (30°24’ S, 152°19’ E; altitude 1300 m). Rearing took place in a greenhouse where caterpillars were grown on cuttings from their host plant, *Acacia irrorata*, which were grown from seeds purchased from the Queensland Forestry Department. Colonies of attendant ants, *Iridomyrmex mayri,* were collected from Toohey Forest in Nathan, Queensland. The experiment was carried out in a growth chamber in Cambridge, MA, USA. While local adaptation between *Iridomyrmex* ants and *J. evagoras* caterpillars has been observed (Fraser et al., 2002) and could cause difficulties with pairing non-locally adapted partners, we found that ants from Toohey Forest readily tended caterpillars from Ebor.

To keep ants from escaping, the sides of nest boxes and experimental bins were coated with Fluon (Northern Chemical Company, Woonsocket, RI), a slippery Teflon material. Each bin contained a central ant nest box and six to 12 plastic rearing boxes, of which half (the “ants” treatment) were connected through hollow, clear, plastic tubes to the central ant nest. The “no ants” treatment boxes were left unconnected. The ant nests contained enough worker ants to tend the caterpillars that were available to them, although exact numbers of attendant ants per larva were not recorded consistently over time, and are likely to be fewer than those found in nature. In total there were 50 caterpillar boxes, 25 for the with ant and 25 for the without ant treatments. At the start of the experiment six newly hatched, randomly selected, first instar larvae were added to each box. Fresh cuttings of the host plant were provided daily. Once the larvae reached the fifth and final instar, they were color coded with a drop of paint on the dorsal side of the thorax. To compare developmental times, we used Poisson regression in R version 4.3.3 (R Core Team, 2013) to test for a difference in the number of days between the start of the experiments and when caterpillars reached the last instar.

### Genome sequencing and assembly

To generate a high-quality reference genome, we sequenced thorax tissue from a caterpillar reared from eggs laid in the lab. PacBio HiFi sequencing and HiC were performed at the University of Delaware Genotyping and Sequencing Center. High molecular weight genomic DNA was extracted using a Qiagen MagAttract High Molecular Weight DNA kit. Extracted DNA quality and quantity was assessed using a Qubit and Femto pulse. DNA was sheared to 17 Mb fragments with a Megaruptor (Diagenode) and sheared DNA was prepped for PacBio HiFi with SMRT bell prep kit v3. To perform size selection, Sage Science BluePippin cassettes were used. We generated longread genomic sequences on a single PacBio Sequel IIe cell. We generated HiC data for chromosome scaffolding with the Arima high coverage HiC kit. To assemble and phase the genome, we used Hifiasm (Cheng et al., 2021) with default parameters including HiC data to improve haplotype determination. We filtered the resulting contigs for contamination by clustering our contigs with chromosomes from another lycaenid butterfly, *Lycaena phlaeas (Lohse et al., 2021)*. We clustered using frequencies of tetranucleotide motifs and removed contigs from our dataset that did not cluster with *L. phlaeas* chromosomes. By clustering with *L. phlaeas* chromosomes, we filtered out the mitochondria. To recover the mitochondrial genome, we used MitoHiFi (Uliano-Silva et al., 2023) on the original contigs produced by hifiasm. To get a chromosome-level assembly, we aligned HiC reads to the hifiasm assembly using Chromap (Zhang et al., 2021) and scaffolded the contigs into chromosomes using YaHS (Zhou et al., 2023). To identify telomeric repeats in our chromosomes, we used tidk (Brown et al., 2025) with the Lepidoptera telomere library. To mask repeats, we generated a custom repeat library using RepeatModeler v2.0.1 (Flynn et al., 2020) and masked with RepeatMasker v4.1.2.p1 both contained in the EDTA (Su et al., 2021) singularity container. Genome statistics were calculated with the gaas_fasta_statistics.pl script from the Genome Assembly and Annotation Service (https://github.com/NBISweden/GAAS).

### Genome annotation

To annotate genes in the *J. evagoras* assembly, we used BRAKER3 (Gabriel et al., 2024). BRAKER3 combines RNA sequencing data with protein sequence data. We used random larval samples from our RNA sequencing data that included a sample from head and abdominal tissue (see RNA extraction and sequencing) along with two random adult RNA samples from head and abdominal tissue. We aligned the RNA reads using hisat2 (Kim et al., 2019) after trimming reads with fastp (S. Chen et al., 2018). As protein input for the annotation, we used the arthropod database (v11) from OrthoDB (Kuznetsov et al., 2023). To remove redundant and overlapping annotations from the gff3 files produced by BRAKER3, we filtered with AGAT (Dainat, 2023) using the agat_sp_fix_overlaping_genes.pl script.

### RNA extraction and sequencing

To perform RNA sequencing on *J. evagoras* from the ‘ant’ and ‘no ant’ treatments, 18 caterpillars (after reaching the final instar) and 10 adults from both treatments were flash frozen. Caterpillars were thawed and abdomens (segments posterior to the true legs) and heads were dissected into RNAlater (Invitrogen AM7021) for RNA sequencing. We extracted RNA with the Qiagen RNEasy Total RNA kit and prepared mRNA using the prepX mRNA kit (Cat. No. 640097) run on the Apollo System (TaKaRa Bio). After RNA quantification, we filtered out samples that failed to extract leaving six abdomens and seven heads from caterpillars that were not reared from ants and eight abdomens and seven heads from caterpillars that were reared with ants. Paired end samples were run on two lanes of two Illumina HiSeq 2500 flowcells. Adult tissues were only used for genome annotation (see above) and were filtered out prior to differential expression analysis. We also filtered out one caterpillar head sample that appeared to be mislabeled as head tissue, but that clustered with abdomen tissue. Including this sample as head tissue did not meaningfully affect our results (data not shown).

### Differential expression analysis

To perform differential expression analysis, we aligned our paired end reads to our *J*. *evagoras* assembly using Hisat2 (Kim et al., 2019) after filtering with fastp (S. Chen et al., 2018). We quantified reads that aligned within genes with featureCounts (Liao et al., 2014). To analyze this count data, we first filtered out genes with fewer than 10 reads across all samples and performed differential expression analysis with DEseq2 (Love et al., 2014). We fit a model with ant association (yes or no) and tissue type (head or abdomen) as categorical variables. To determine whether ant association affected gene expression, we fit a model for comparing high-dimensional data called a PERMANOVA using the vegan package in R (Anderson, 2017; Dixon, 2003). In this model, we tested for the effect of ants and of tissue. To identify differentially expressed genes specifically in response to ants, we used contrasts in DEseq2 to compare gene expression in heads, abdomens, or heads and abdomens combined.

### Functional annotation of proteome and functional enrichment

To assign functions to our annotated proteins, we used a structural approach that has been shown to be more accurate for non-model organisms (Ruperti et al., 2023). To generate protein structures for *J. evagoras* proteins, we used omegafold (Wu et al., 2022). We excluded some large proteins from structure generation because of computational and time constraints. We then mapped our *J. evagoras* structures to known structure databases using Foldseek (Van Kempen et al., 2024) with an e value cut-off of 10^-5^. Because of computational constraints, we mapped all structures to the Alphafold and Swiss-prot structure databases. Only structures that had no matches after being mapped to Alphafold and Swiss-prot were mapped to a third database, the Uniprot50. *J. evagoras* proteins that were mapped were replaced with the amino acid sequence of the best matching structure. This effectively replaces the *J. evagoras* protein sequence, which may have diverged from many sequences in databases, with a better-known protein with a similar protein structure. To infer functional annotations using our updated protein dataset, we used eggNOG-mapper (Cantalapiedra et al., 2021), which aligns protein sequences to a known database to infer annotations like gene ontology, KEGG, and PFAM. To test for enriched GO terms, we used mulea (Turek et al., 2024), a program that calculates enrichment p-values using empirical false discovery rates. To identify genes from specific developmental pathways, we used GO IDs from our structural annotation. For ecdysone genes, we used the GO ID GO:0035075. For notch genes, we used the GO ID GO:0007219. For Wnt genes, we used the GO ID GO:0016055. For Insulin genes, we used the GO ID GO:0008286. For MAPK genes, we used the GO ID GO:0000165. For juvenile hormone genes, we used the GO ID GO:0006716 and also searched for proteins with juvenile hormone binding domains (JHBP) from the PFAM annotations.

### Comparative genomics and selection analysis

To characterize chromosome evolution in *J. evagoras*, we performed pairwise synteny analysis using MCScan in the JCVI library (Tang et al., 2024). We compared our *J. evagoras* assembly to the complete assembly of *Lycaena helle* (Pladevall et al., 2025) and to other chromosome scale assemblies that spanned the available taxonomic diversity of Lycaenidae. As gene annotations, we used only the longest isoforms as described below.

To understand how selection has shaped differentially expressed genes, we used 23 additional lycaenid genomes that spanned the subfamilies Lycaeninae, Theclinae, and Polyommatinae (Supplemental Table 1). For genomes that did not have annotations or RNA sequencing data (Supplemental File 1), we performed genome annotation using BRAKER2 (Brůna et al., 2021) with protein data from other arthropods. For *Eumaeus atala*, we performed genome annotation using BRAKER3 (Gabriel et al., 2024) with protein data and RNA sequencing reads (SRA: SRR11559352). Combining different annotation methods as we have done can inflate the number of lineage specific genes (Weisman et al., 2022), but this is unlikely to affect our results as we are not focused on lineage specific genes and there is no relationship between annotation method and ant association status (ΔAIC = 3.805 of phylogenetic logistic regression fit with annotation method relative to a null model fit to only the intercept).

For all subsequent analyses, we used only the longest isoforms that we identified with AGAT (Dainat, 2023). To put individual genes into gene families, we used orthofinder v2.5.5 (Emms & Kelly, 2019). We used a custom species tree with orthofinder that we generated with 200 concatenated BUSCO proteins. We identified and extracted BUSCO proteins using the leipdoptera_od12 database and BUSCO v6.0.0 (Simão et al., 2015) and aligned them with MAFFT v7.490 (Katoh & Standley, 2013) using the L-INS-I algorithm. We then inferred 10 maximum likelihood species trees with IQ-Tree v2.3.0 (Minh et al., 2020) after selecting a model of sequence evolution using ModelFinder with default parameters (Kalyaanamoorthy et al., 2017). Branch support of the best of the 10 trees was assessed using UFBoot2 (Hoang et al., 2018; Mo et al., 2023). The topology of this tree was consistent with more detailed phylogenetic analyses of lycaenid evolution (Espeland et al., 2018; Kawahara et al., 2023). We assigned species as being ant associated depending on reports from the literature (reviewed in Pierce and Dankowicz 2022a).

To characterize patterns of selection, we used RELAX (Wertheim et al., 2015) and BUSTED-E (Selberg et al., 2025) as implemented in Hyphy version 2.5.62 (Kosakovsky Pond et al., 2020). RELAX works by comparing a test set of branches in a gene tree to a control set of branches. In our analysis, genes from species that had lost ant association were the test set as we expected them to have relaxed selection if selection on ant response genes involves ant association.To account for alignment error before inferring relaxed selection, we used BUSTED-E (Selberg et al. 2024), which infers patterns of selection while simultaneously identifying and filtering out alignment errors. In addition to filtering alignments, BUSTED-E also tests for evidence of positive selection within a gene family (Selberg et al., 2025). However, we must note that this is a test for positive selection anywhere in the gene family and does not reflect differential selection between tended and untended species. Both RELAX and BUSTED-E require codon alignments and phylogenetic trees to infer selection. To generate codon alignments, we used the codon-aware alignment implemented in prank v.170427 (Löytynoja, 2013) and used the filtered alignments from BUSTED-E for selection inference. To generate phylogenetic trees, we aligned proteins with MAFFT (Katoh & Standley, 2013) (Katoh and Standley 2013) using the L-INS-I algorithm and inferred trees with IQTree (Minh et al., 2020).

To test for differences in selection, we compared 1,088 ant response gene families with the larger set of all background gene families with at least one *J. evagoras* gene (10,744 total gene families) by bootstrap resampling. Gene families were categorized as relaxed or not according to the k parameter that is inferred by RELAX (k < 1 is relaxed selection while k > 1 is intensified selection). Gene families were categorized as having experienced positive selection according to the likelihood ratio test implemented in BUSTED-E. We corrected for multiple comparisons with relaxed and positive selection analyses using the Benjamini-Hochberg correction before bootstrapping. In our bootstrap analysis, we generated background distributions by taking 10,000 random samples of a size equal to our experimental sample from the 10,744 total gene families. For each random sample, we calculated the proportion of relaxed or positively selected gene families. To calculate a p-value, we tested how many of our random samples had more relaxed or positive gene families than the experimental set. To make this p-value two-sided, we multiplied our original p-value by two. To compare upregulated and downregulated genes, we fit logistic regression models in R.

To understand regulatory changes associated with ant association, we tested for enrichment of transcription factor binding motifs across lycaenid genomes. We first extracted regions upstream of all genes in orthogroups with ant response genes. Using flank in bedtools v2.31.0 (Quinlan & Hall, 2010), we extracted up to 7Kb regions upstream of the start codon of each gene. Sequences shorter than 7Kb were extracted if other coding genes were within 7Kb the 7Kb upstream window using the intersect and extract functions in bedtools. To identify transcription factor binding motifs, we used the command line version of FIMO (Grant et al., 2011) in MEME Suite v5.9.9 (Bailey et al., 2009) using the JASPAR 2026 (Ovek Baydar et al., 2026) insect database as queries. We accepted multiple comparison corrected hits if their q-value was less than 0.1. To normalize counts for each orthogroup, we calculated the mean count for each species for each orthogroup following Ploessl and Jones (2026) and then summed these counts to generate a count per species. We then tested for differences in motif counts between ant associated and non-ant associated species using phylogenetic generalized linear models in the *phylolm* R package (Tung Ho & Ané, 2014) with Poisson link after rounding to get integers. To correct for multiple comparisons across all tested motifs, we adjusted p-values with the Benjamini-Hochberg correction.

## Results

### A chromosome-scale genome for *J. evagoras*

We generated a reference genome for the highly ant associated lycaenid *Jalmenus evagoras* using PacBio longread sequencing. We generated two haplotypes with 30X coverage that were phased using HiC data. The longest haplotype was 448 megabases (Mbs) and contained the Z and W chromosomes while the shorter secondary haplotype was 397 Mbs. After scaffolding our longest haplotype with HiC data, our assembly resembled other members of the Lycaenidae with 23 autosomes and W and Z sex chromosomes (Figure 1B). Our assembly was highly contiguous as exemplified by an overall contig N50 of more than 19 Mbs (Figure 1C) and many of our chromosomes containing telomeric repeats (Figure S1). Like other high-quality lycaenid genomes, our assembly was highly complete with BUSCO single-copy completeness scores approaching 99% (Figure 1C). Using BRAKER3 (Gabriel et al., 2024), we annotated 12,623 protein-coding genes. Synteny analysis found high levels of synteny (Figure 1D) relative to the complete *Lycaena helle* genome (Pladevall et al. 2025) and other chromosome-scale lycaenid genomes (Figure S2).

**Figure 1:**
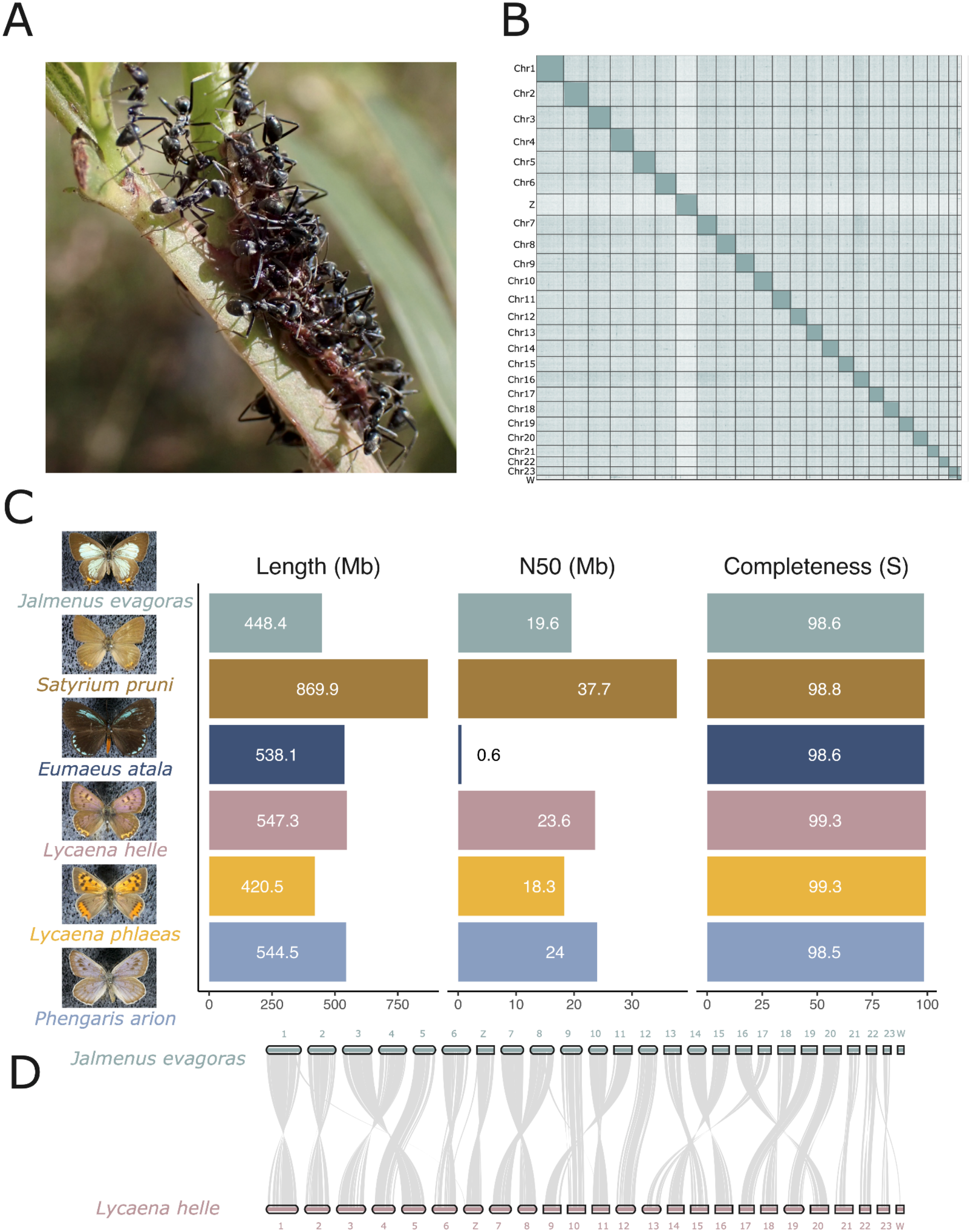
Chromosome-scale genome assembly of the Australian Imperial Blue butterfly, *Jalmenus evagoras*. (A) *J. evagoras* caterpillars are highly associated with several species of ants in the genus *Iridomyrmex* (seen here with workers of *I. mayri*). (B) Hi-C contact map of *J. evagoras* chromosomes. (C) Genome statistics from other lycaenid butterflies with sequenced genomes to compare to new *J. evagoras* assembly (top). Length and N50s are given in megabases (Mb). Completeness is given as the percentage of single copy (S) BUSCO genes. The *Eumaeus atala* assembly was generated from short reads while all others are from long read sequencing. (D) synteny plot of orthologous genes of *J. evagoras* (top) and the complete genome of *Lycaena helle* (bottom). Photo in (A) was provided by Jocelyn Wang. Photos in (C) are from MCZbase.

### Ant presence affects transcription of metabolic and developmental genes in *J. evagoras*

To better understand how being tended by ants affected *J. evagoras*, we reared caterpillars from eggs with and without ants. Though not significant, caterpillars reared with ants reached the last instar faster than those without ants (Poisson regression: estimate = 0.090, std = 0.084, p = 0.286; Figure 2A). To characterize changes due to ants at the transcriptomic level, we performed RNA-sequencing of caterpillar heads and abdomens from individuals that were reared with or without ants. We found that transcriptomes clustered according to tissue type (PERMANOVA: F = 34.474, p = 0.001) and ant treatment (Fig 2B; PERMANOVA: F = 5.078, p = 0.016). In principal component space, PC2 clearly separates caterpillars reared with ants from those reared without ants (t-test; p < 0.0001). In caterpillar heads, we found 142 differentially expressed ‘ant response genes’ (Figure 2C). Most of these ant response genes in the head were downregulated (Figure 2D). In caterpillar abdomens, we found 521 ant response genes, 328 of which were upregulated. To detect ant response genes at the level of whole caterpillars, we performed differential expression analysis on the combined dataset that included both head and abdomen tissues. In this combined analysis, we found 920 ant response genes, 371 of which were upregulated.

**Figure 2:**
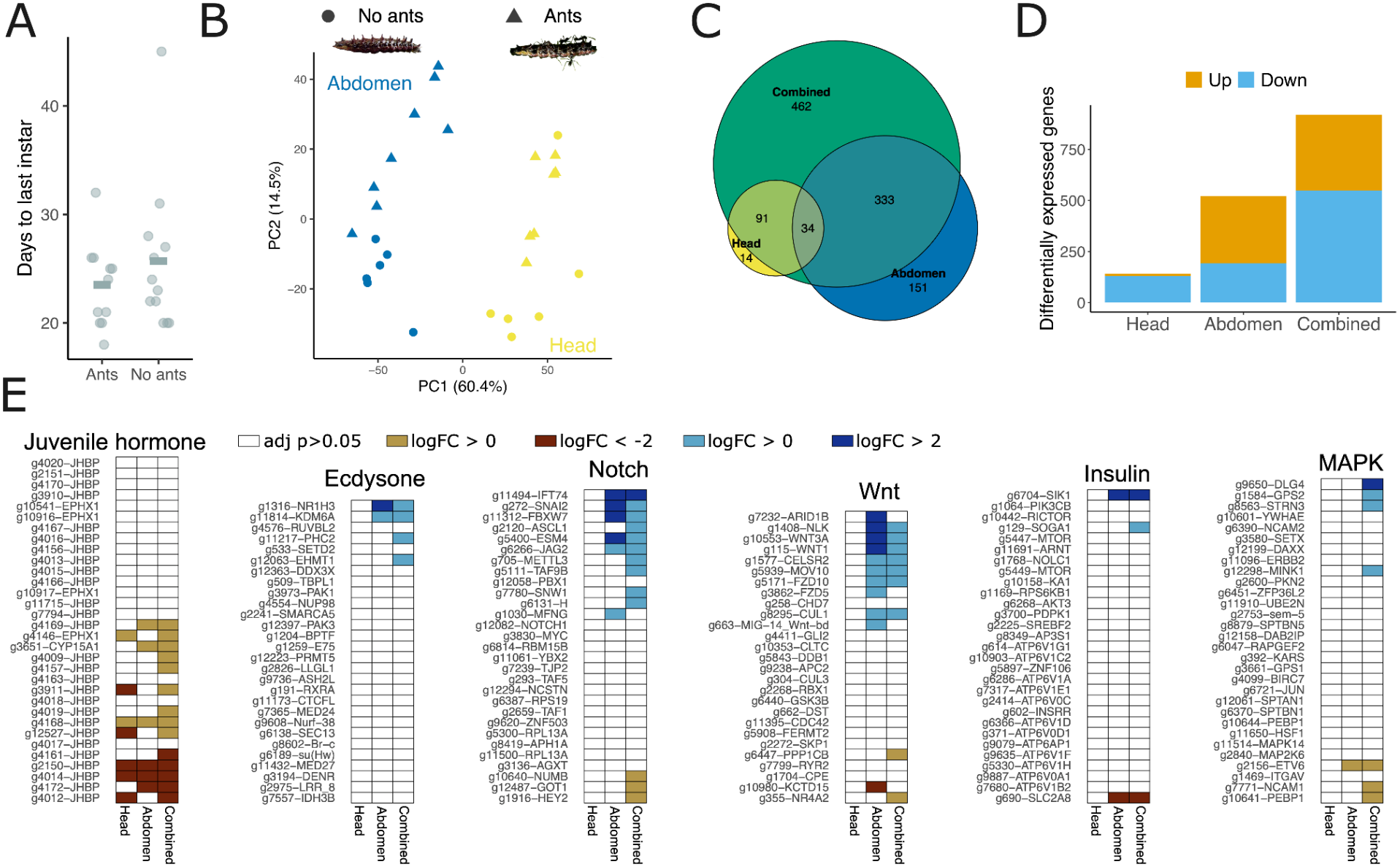
Ants affect larval *J. evagoras* gene expression. (A) Plot of days until caterpillars reached the last instar in caterpillars reared with and without ants (N = 11 with ants and 12 with no ants). Horizontal bars show the mean (Poisson regression: estimate = 0.090, std = 0.084, p = 0.286). (B) Principal components analysis of gene expression in larval abdomens and heads (colors;PERMANOVA: F = 34.474, p = 0.001 ) when reared with or without ants (shapes; PERMANOVA: F = 5.078, p = 0.016 ). Ant and no ant treatments can be separated along PC2 (t-test; p < 0.0001). (C) Overlap between differentially expressed genes in heads, abdomens, and when both tissues were combined. (D) Number of up and downregulated genes in larval heads, abdomens, and combined. (E) Differentially expressed genes in developmental pathways. Gene names include the gene number as annotated by BRAKER3 along with either the preferred name or PFAM description from our structural annotation using eggNOG-mapper. Genes that are dark or light blue were upregulated in ant treatments relative to no ant treatments with a log fold change greater than 2 or 0, respectively. Genes that are dark or light brown were downregulated in ant treatments relative to no ant treatments with a log fold change less than -2 or 0, respectively. Columns show differential expression for the head, abdomen, and combined datasets.

To understand gene functions that were up or down regulated in our different comparisons, we generated a functional annotation of the *J. evagoras* proteome using a protein-structure informed annotation pipeline (Ruperti et al., 2023). This structural annotation increased the number of proteins with associated gene ontology (GO) terms from 62% to almost 75%, and the number of proteins with associated PFAM domains from 85 to 89% (Figure S3).

Using our structural annotation of gene functions, we performed GO enrichment for our differentially expressed genes. Broadly, we found that developmental genes are upregulated and metabolism genes are downregulated when caterpillars are tended by ants (Figure S4). Looking more specifically at genes involved in development, we found a pattern of increased expression of ecdysone, Notch, Wnt, insulin, and MAPK related genes in response to ants and reduced expression of juvenile hormone related genes and (Figure 2E). This pattern was mostly present in our abdomen and combined datasets and less so in larval heads.

### Symbiosis with ants has shaped the evolution of ant response genes across lycaenids

To understand how symbiosis with ants has affected the evolution of ant response genes, we took a comparative approach. Using genomes of other lycaenid species, we put ant response genes into gene families and tested for selection. First, we looked for enriched positive selection in genes that showed differential expression patterns in response to ant tending (‘ant response genes’). Evidence for this was limited (Figure S5). Next, we asked whether ant response genes show signatures of relaxed selection in species that do not form symbioses with ants (Figure 3A). If these genes function in the symbiosis, we expected purifying selection on these genes to weaken in lineages that have lost symbiosis with ants. In other words, symbiosis genes should be free to evolve according to relaxed selection when a species loses symbiosis with ants.

**Figure 3:**
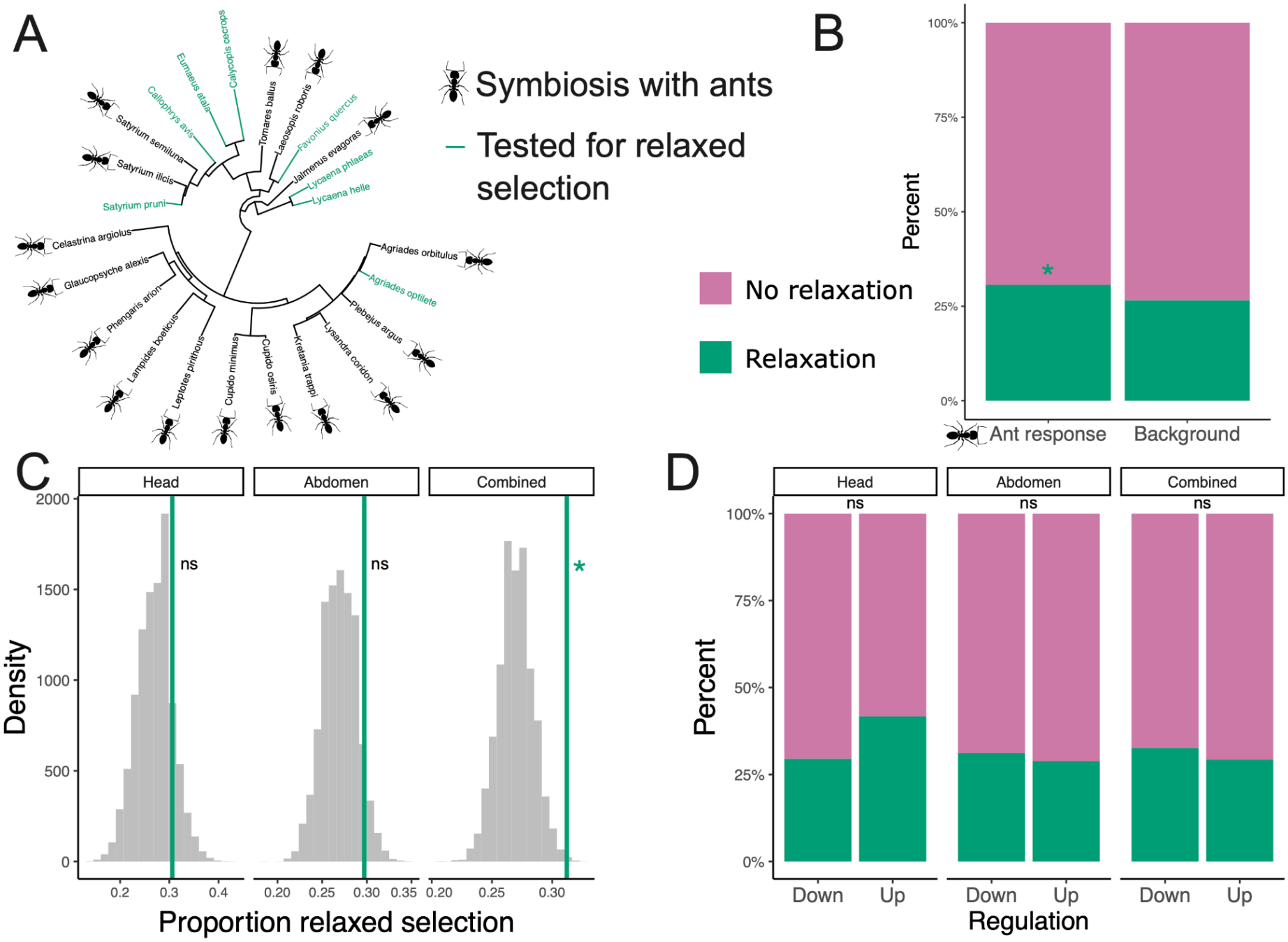
Ant response genes show signatures of ant-related selection. (A) Phylogenetic tree of lycaenid species that are used to infer relaxed selection. We tested species that have largely lost overt symbiosis with ants (green) compared to those that have maintained symbiosis with ants (black). (B) Patterns of relaxed selection for lineages that have lost symbiosis compared to background across all gene families that contain ant response genes (bootstrap p-value = 0.0224). Asterisk indicates significant difference between ant response and background gene families. (C) Patterns of relaxed selection compared to bootstrapped values from background gene families for each tissue type (head: p = 0.3136; abdomen: p = 0.1606; combined: p = 0.0386). (D) Patterns of relaxed selection between up and downregulated gene families for each tissue type. Non-significant p-values are indicated with “ns” while significant bootstrap p-values are shown with an asterisk. Ant symbols were downloaded from PhyloPic (https://www.phylopic.org/).

We found that symbiosis with ants is a driver of evolution in ant response genes. We found that ant response gene families were more often experiencing relaxed selection in lineages that have lost overt symbiosis with ants compared to randomly sampled background gene families (bootstrap p-value = 0.0224; Figure 3B). This overall pattern appeared to be driven by ant response genes in the combined gene set as these genes were different from the background (bootstrap p-value for combined = 0.0386; Figure 3C), though we observed more relaxation in both the head and abdomen gene sets. Whether genes were up or down regulated did not affect whether gene families experienced relaxed selection (Figure 3D). These results show that selection from ants is a likely driver of evolution in differentially expressed genes.

### Symbiosis with ants affects maintenance of a key transcription factor binding site across lycaenids

Following our finding that symbiosis with ants affects selection on ant response genes, we wondered if symbiosis with ants would also affect the evolution of regulatory motifs of these genes. To test this, we identified known insect transcription factor binding motifs upstream of ant response genes across the lycaenid genomes. We then used phylogenetic generalized linear models to test for differences in the number of transcription factor binding sites between symbiotic and non-symbiotic lycaenids. We were able to identify eight transcription factor binding sites in high enough numbers across all species. To ensure that our results were not explained by the number of total length upstream sequence, we first tested for differences in this quantity, but symbiotic and non-symbiotic lycaenid species did not differ (p = 0.5757). Moving to transcription factor binding motifs, only one motif was different between symbiotic and non-symbiotic lycaenid species (Figure 4). Lycaenid species that have lost symbiosis had fewer *broad* binding sites than species that form symbioses with ants (phylogenetic Poisson regression estimate = 0.501, fdr corrected p = 0.003).

**Figure 4:**
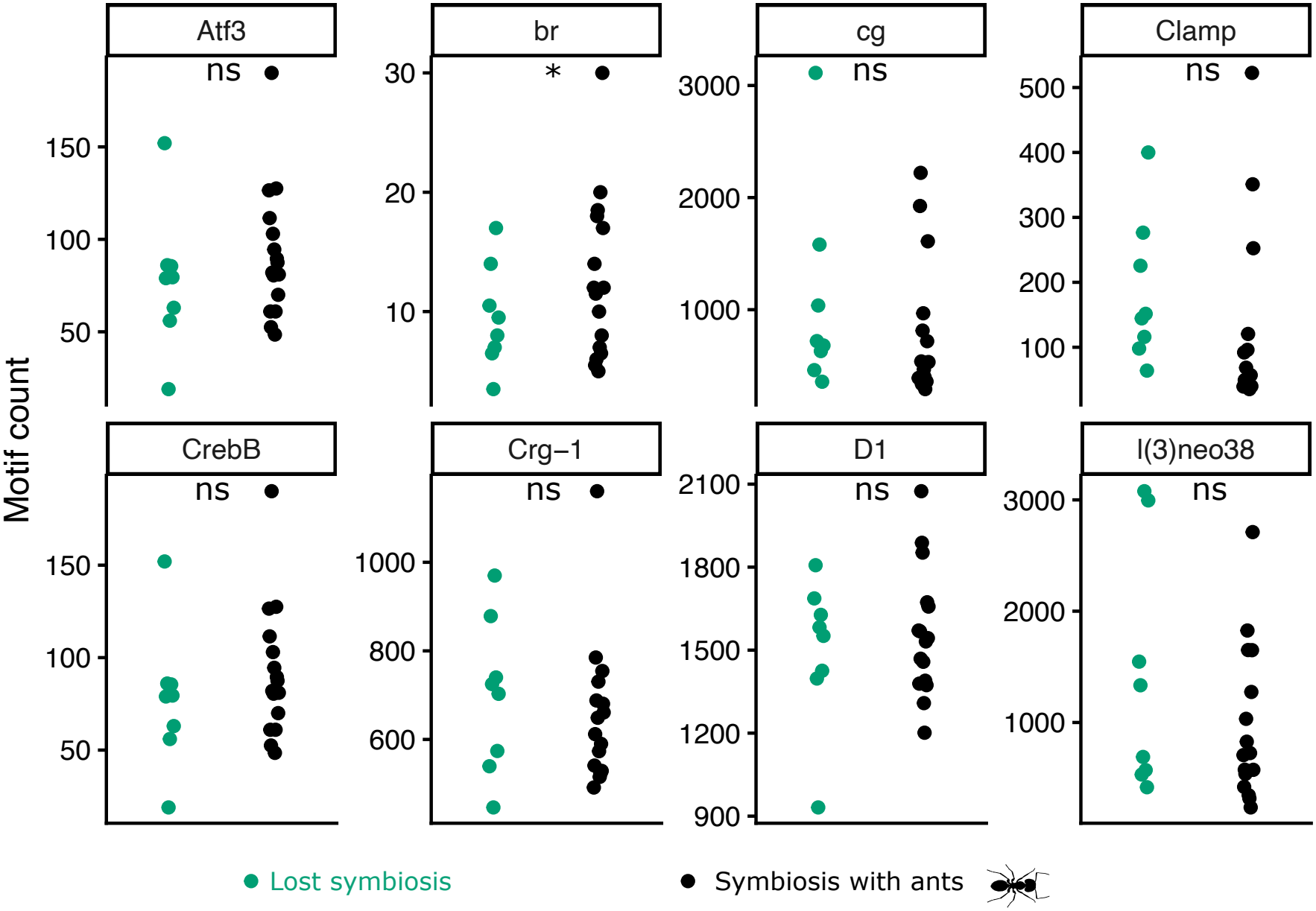
Species that have lost overt ant association had fewer *broad* (br) binding motifs in ant response genes (phylogenetic Poisson regression estimate = 0.493, fdr corrected p = 0.002). Plots show per species counts of different transcription factor binding motifs (names in boxes above plots). Species that form symbioses with ants are shown in black and those that do not have overt symbiosis are shown in green. “ns” indicates non-significant comparisons between ant and no ant treatments while asterisks indicate significant (p < 0.05) comparisons.

## Discussion

Growth and developmental consequences of symbiosis with ants have been documented across a number of species (Cushman et al., 1994; Fiedler & Hölldobler, 1992; Fiedler & Saam, 1994; Fraser et al., 2001; Kaminski & Rodrigues, 2011; Mizuno et al., 2019; Trager et al., 2013; Wagner, 1994) including *J. evagoras* (Baylis & Pierce, 1992; Pierce et al., 1987). However, the genetic underpinnings of obligate symbioses with ants have not been explored. Here, we investigated transcriptional changes related to growth and developmental changes associated with being tended by ants.

*Jalmenus evagoras* is an Australian endemic lycaenid butterfly with highly ant-associated caterpillars that exhibits development changes with ant tending (Kitching, 1983; Pierce et al., 1987; Pierce & Nash, 1999). We generated a high-quality chromosome-scale reference genome for this species (Figure 1). By pairing longread sequencing with HiC, we were able to resolve the two sex chromosomes of *J. evagoras*. We identified and functionally annotated genes using RNA, protein, and structural evidence. Because *J. evagoras* occupies a key position on the lycaenid phylogeny as an early branching member of the most diverse subfamily (Espeland et al., 2018; Kawahara et al., 2023), these new genomic resources will be useful for future research on *J. evagoras* and lycaenid butterflies more generally along with larger scale projects focused on lepidopteran genome evolution (Hoile et al., 2025; Wright et al., 2025).

We found both developmental and transcriptomic evidence that *J. evagoras* development is modified when caterpillars are tended by ants. After rearing caterpillars with and without ants, we found that those with ants developed faster, though in contrast to previous studies (Pierce et al., 1987) this effect was not significant (Figure 2A). When differences in development had been observed before, sample sizes were over 100 individual caterpillars and the difference in development time was about 19% (23.3 vs 28.2 days) (Pierce et al., 1987). In this previous study, caterpillars were also tended by many more ants due to larger ant colony sizes. Here, we were not attempting to replicate this previous finding and instead were focused on a more controlled experiment to look for genetic signatures of ant tending on J. evagoras caterpillars. Consistent with this, we found that ant presence affected gene expression in our samples (Figure 2B) and these gene expression changes likely affected development as revealed by our functional enrichment analyses.

Experiments raising larvae of *J. evagoras* with and without ants suggest that attendant ants may modulate a common suite of developmental and metabolic pathways involved in regulating larval physiology (Baylis & Pierce, 1992; Pierce et al., 1987). Our results show that the juvenile hormone and ecdysteroid pathways are the most likely candidates (Figure 2). During normal insect development, pupation is the result of decreased juvenile hormone in the haemolymph and a pulse of ecdysteroid (Jindra et al., 2013). Our differential expression results support this pattern, with caterpillars reared with ants showing downregulation of juvenile hormone genes and upregulation of ecdysone genes relative to caterpillars reared without ants (Figure 2). Ant attendance may alter these pathways by affecting the weight where larvae commit to pupation, the so-called “critical weight” (Nijhout, 1975, 2015). Interesting candidates that we found in our differential expression analysis and GO enrichment analysis that could potentially affect critical weight are genes involved in Wnt, Notch, Insulin, and MAPK signaling (Figure 2; Figure S4). Because these genes play important roles in growth and development and potentially even in juvenile hormone regulation (Fujiwara et al., 2006; Jindra et al., 2013; Nijhout, 2015), they seem likely to be involved in developmental shifts in response to ant tending. Our finding of decreased expression of juvenile hormone binding proteins also points in this direction. Perhaps the strongest evidence for ant attendance affecting a shift in critical weight is our finding that there are fewer *broad* binding sites in species that have lost ant association (Figure 4). *broad* is an ecdysone responsive transcription factor that is involved in initiating pupation (Jindra et al., 2013; Truman, 2019). Altering the timing of pupation in response to a biotic stimulus such as ant association is unusual in Lepidoptera and warrants further research.

The ant response genes identified here may play a general role in lycaenid adaptation to ants. Using available lycaenid whole genomes, we compared species that maintain overt symbiosis with ants to those that largely do not form symbiosis with ants (Figure 3). Those species that do not overtly form symbiosis with ants still retain adaptations for avoiding ant aggression (for example pore cupola organs) but lack adaptations for long-term ant association (dorsal nectary organs and tentacle organs). The loss of a trait can be a powerful tool to find genes related to the trait as trait loss means that selection will be relaxed for genes underlying the trait (Hiller et al., 2012). We sought to exploit this to test whether symbiosis with ants was important for maintaining selection on ant response genes. Our results show that species that have largely lost overt symbiosis have more relaxed selection in ant response genes relative to background genes than those that form symbioses with ants (Figure 3). More relaxation in species that have lost overt ant association suggests that selection from ants is important in ant response genes. Moreover, those without overt symbiosis have fewer *broad* binding motifs upstream of ant response genes (Figure 4). Broad is interesting because it is regulated by ecdysone (Jindra et al., 2013) and because of its correlation with social behavior in bees (Kapheim et al., 2015). Symbiosis with ants then appears to be preventing the relaxation of ant response genes and preserving *broad* binding motifs.

Future studies using comparative genomics to understand the physiological effect of ants on lycaenids will benefit from more extensive sampling across lycaenids. Genomes exist for only a subset of lycaenid diversity that includes the subfamilies Lycaeninae, Theclinae, Polyommatinae, and most recently Miletinae (Fang et al., 2026). Available genomes mostly include facultatively associated species whose interactions with ants appear to be largely mutualistic and that can be found without ants occasionally. Our *J. evagoras* genome is useful as an exemplar of an “obligate” species that needs ants to survive in the wild. Future genome sequencing should fill in earlier branching lycaenid subfamilies including Curetinae, Poritiinae, and Aphnaeinae to understand the consequences of different kinds of symbiotic interactions with ants.

Our results are consistent with a model where symbiosis with ants is maintaining selection on ant response genes across lycaenid species. Our results thus complement other analyses on smaller sets of genes that found that ant association may drive sequence evolution in lycaenid species (Pellissier et al., 2017; Schär et al., 2018). More detailed work is needed to understand whether lycaenids have experienced evolutionary addiction (Hammer, 2023) or some other evolutionary process is likely at play.

Developmental regulation being shaped by ants may reflect an ecological trade-off for caterpillars. In the lab, caterpillars of *J. evagoras* raised with ants tend to develop faster while those reared without ants tend to pupate at a larger size. Investing more in growth when ants are not available could increase the chances that a caterpillar makes it to adulthood. While larger caterpillars of some Lepidoptera have been found to be better at fighting off parasitoids (Gross, 1993), it is difficult to imagine that this benefit could possibly outweigh the cost of almost certain death for caterpillars of this obligately ant-associated lycaenid developing without ants under natural field conditions (Pierce et al., 1987). Adding to the complexity, female adults that emerge from tended and untended pupae also differ significantly in the number of mature eggs in their oocytes (Pierce & Nash, 1999). A full accounting of the fitness consequences due to altered development is not possible at this time. More generally, the fitness effects of symbiotic interactions vary in a context dependent way that makes overall assessments difficult when local environments are heterogeneous across time and space (Bronstein, 1994; Fowler et al., 2024; Scott et al., 2022, 2024).

An interesting future direction is to explore how development is shifted in other lycaenid species by ant attendance. Measured effects of ant attendance on developmental times and adult sizes vary considerably between different species (Baylis & Pierce, 1992; Fiedler & Hölldobler, 1992; Fiedler & Saam, 1994; Kaminski & Rodrigues, 2011; Mizuno et al., 2019; Pierce et al., 1987; Robbins, 1991; Trager et al., 2013; Wagner, 1994). In the few cases where differences between the sexes have been assessed, ant association can also have very different effects on males versus females. Perhaps these sex specific differences are because of different physiological requirements for adults of each sex to ensure reproductive success (Mizuno et al., 2019; Pierce et al., 1987; Trager et al., 2013), but more work is needed on this topic. More work is also needed to understand the impact of different methods of rearing caterpillars with and without ants. Current studies have employed a number of different rearing methods making them difficult to compare. For example, field versus laboratory experiments found different effects on developmental times of facultatively ant-associated larvae of *Glaucopsyche lygdamus* (Fraser et al., 2001; Pierce & Easteal, 1986). Controlled experiments like the one performed here using intact ant colonies (containing queens, workers and brood) where workers are allowed to forage on secretions from caterpillars feeding on live host plants are difficult to carry out, but they seem likely to yield different results from treatments in which individual workers plucked from the field are simply enclosed with caterpillars feeding on cuttings to simulate natural tending.

While we have focused mostly on developmental genes, other functions (Figure S4) appeared to be enriched in caterpillars that were reared with ants. We expected to find evidence of genes related to secretion in caterpillar abdomens, but interestingly, we did not find clear signatures of secretion. Lycaenid caterpillars possess a specialized exocrine gland, the "dorsal nectary organ" on the seventh abdominal segment that produces nutritious secretions for attendant ants (Malicky, 1970; Pierce et al., 1987; Pierce & Dankowicz, 2022a). Caterpillars might be expected to tune gene expression in this organ depending on the presence or absence of ants. However, we did not see obvious signals that dorsal nectary organ function changed with ant presence, suggesting that lycaenid caterpillars do not modify the function of the dorsal nectary organ with ant presence. More targeted sequencing of only organs or single-cell sequencing could reveal more subtle changes that we did not detect with the bulk sequencing approach employed here. Nevertheless, our results show that lycaenids caterpillar evolution has been shaped by their interactions with ants and suggests relevant pathways for future study.

## Data Statement

Sequences will be submitted to GenBank and SRA upon acceptance. Code to perform the analyses can be found at https://github.com/treyjscott/jalmenus_evolution.

## Acknowledgements

We thank Jocelyn Wang for photos of *J. evagoras* and Sam Arsenault and Adam Freedman for comments on the manuscript.

## Supplementary figures & tables

**Figure S1:**
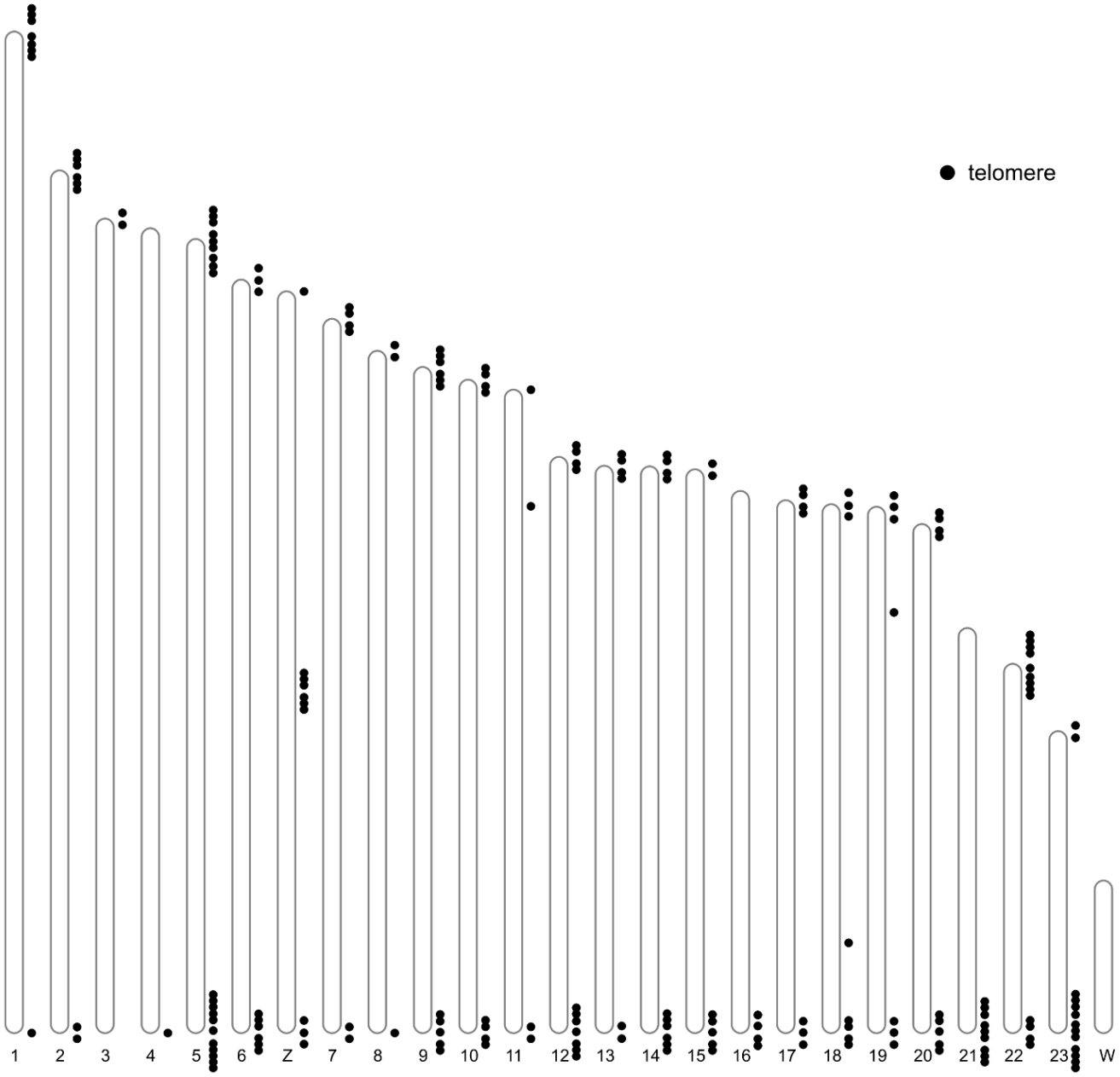
Position of telomeric repeats on *J. evagoras* chromosomes.

**Figure S2:**
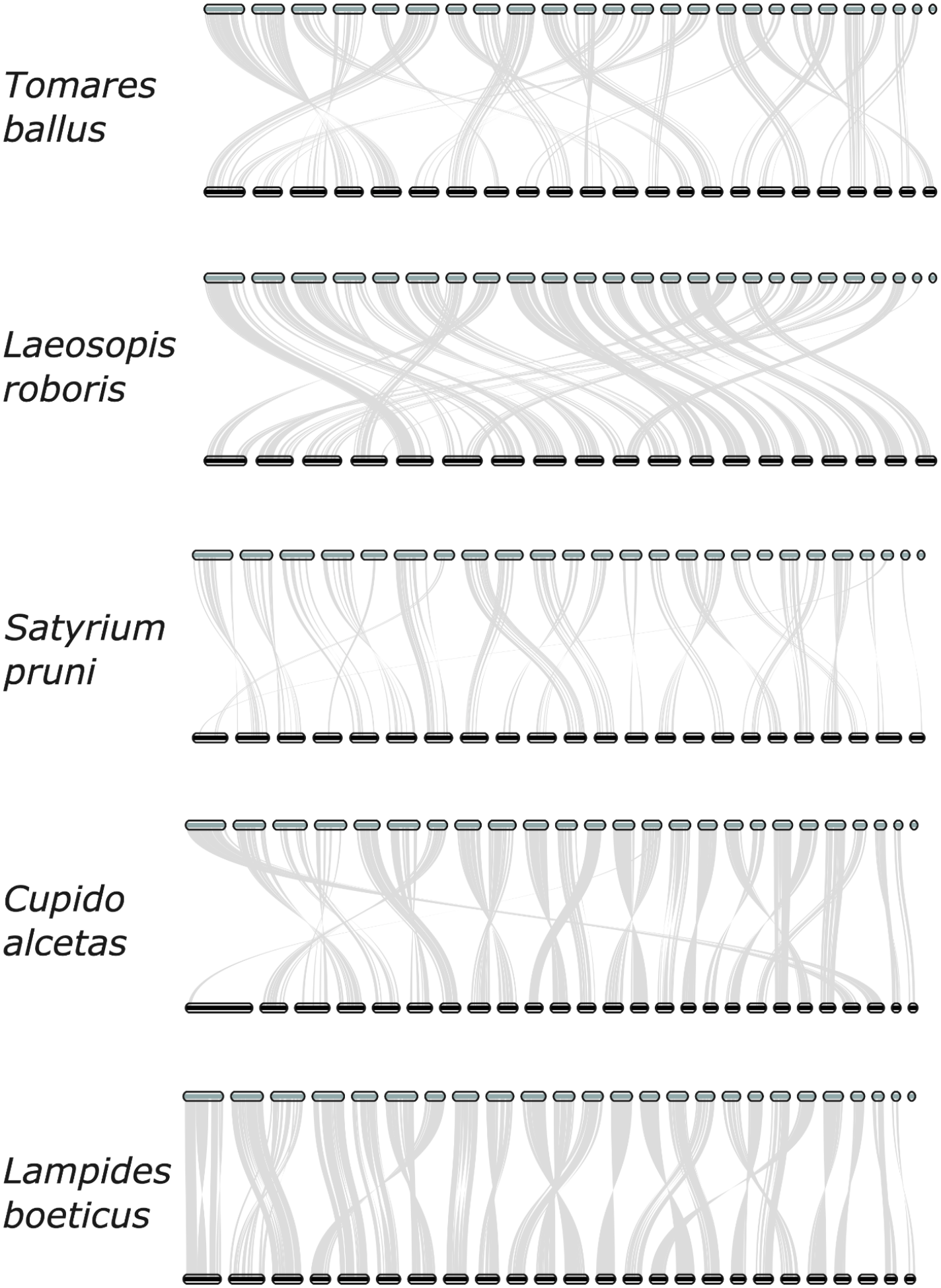
Synteny between *J. evagoras* (blue) and other lycaenid genomes (black; names on the left).

**Figure S3:**
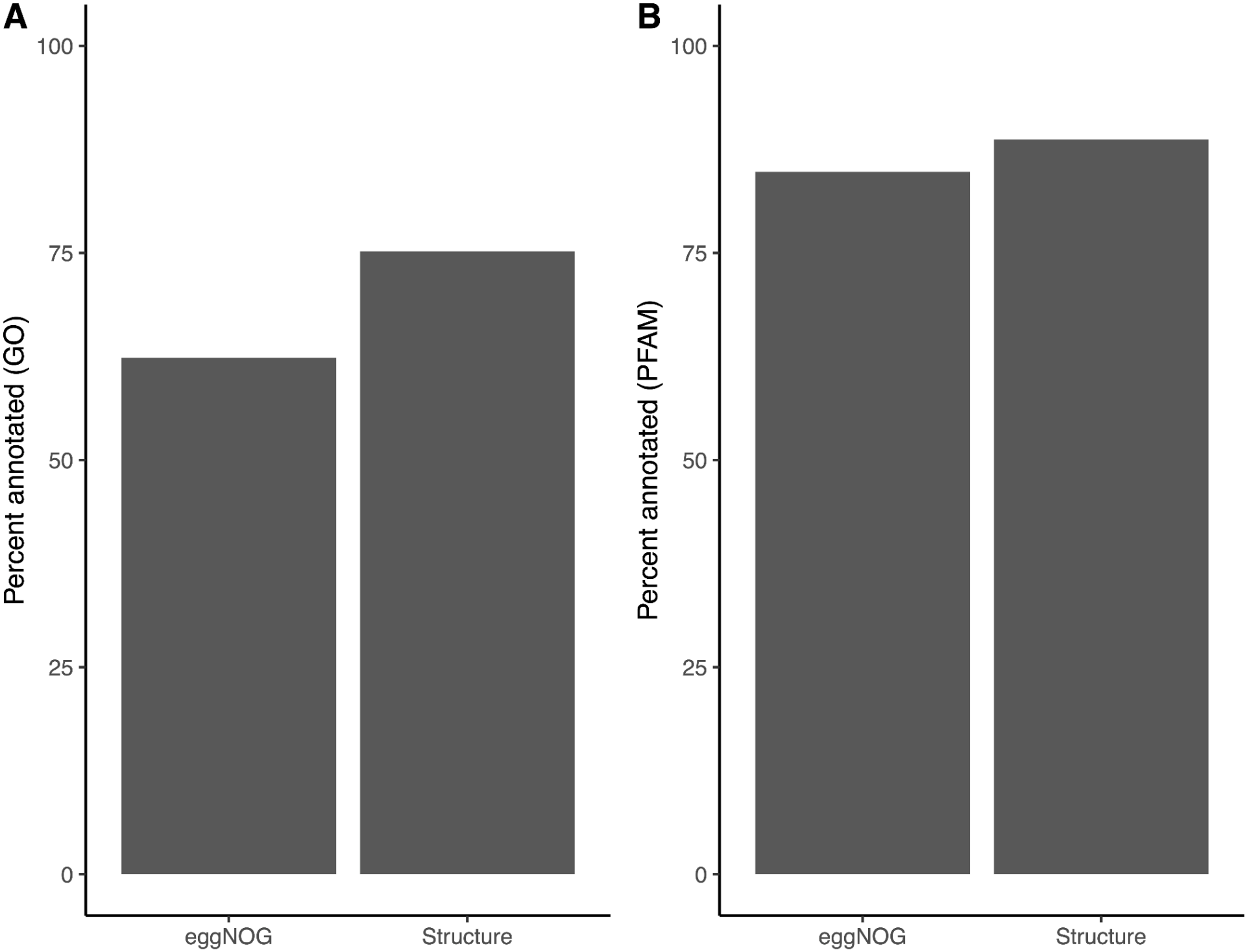
Incorporating structural information improves functional annotation of gene ontology (GO) terms (A) and PFAM domains (B) relative to annotations based on only amino acid sequence (eggNOG). Structures for proteins were generated with omegafold.

**Figure S4:**
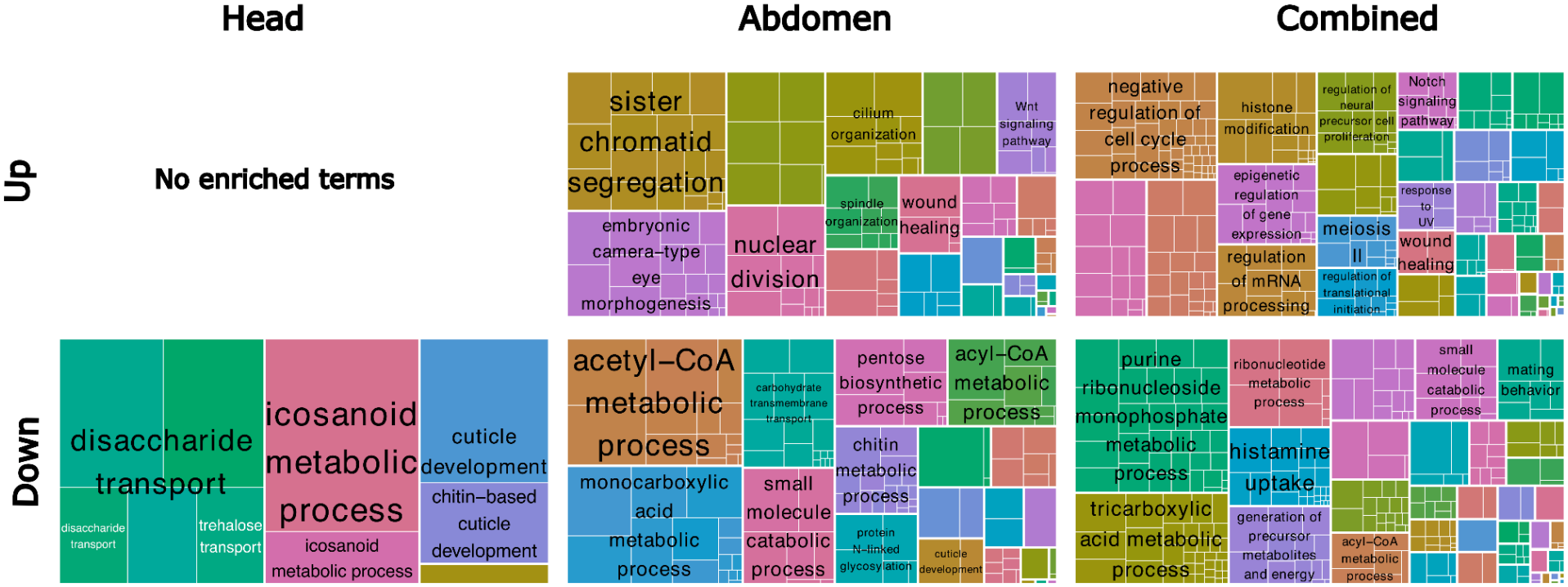
Enriched gene ontology (GO) terms for up and down regulated genes expressed in the larval head, abdomen, and combined tissues.

**Figure S5:**
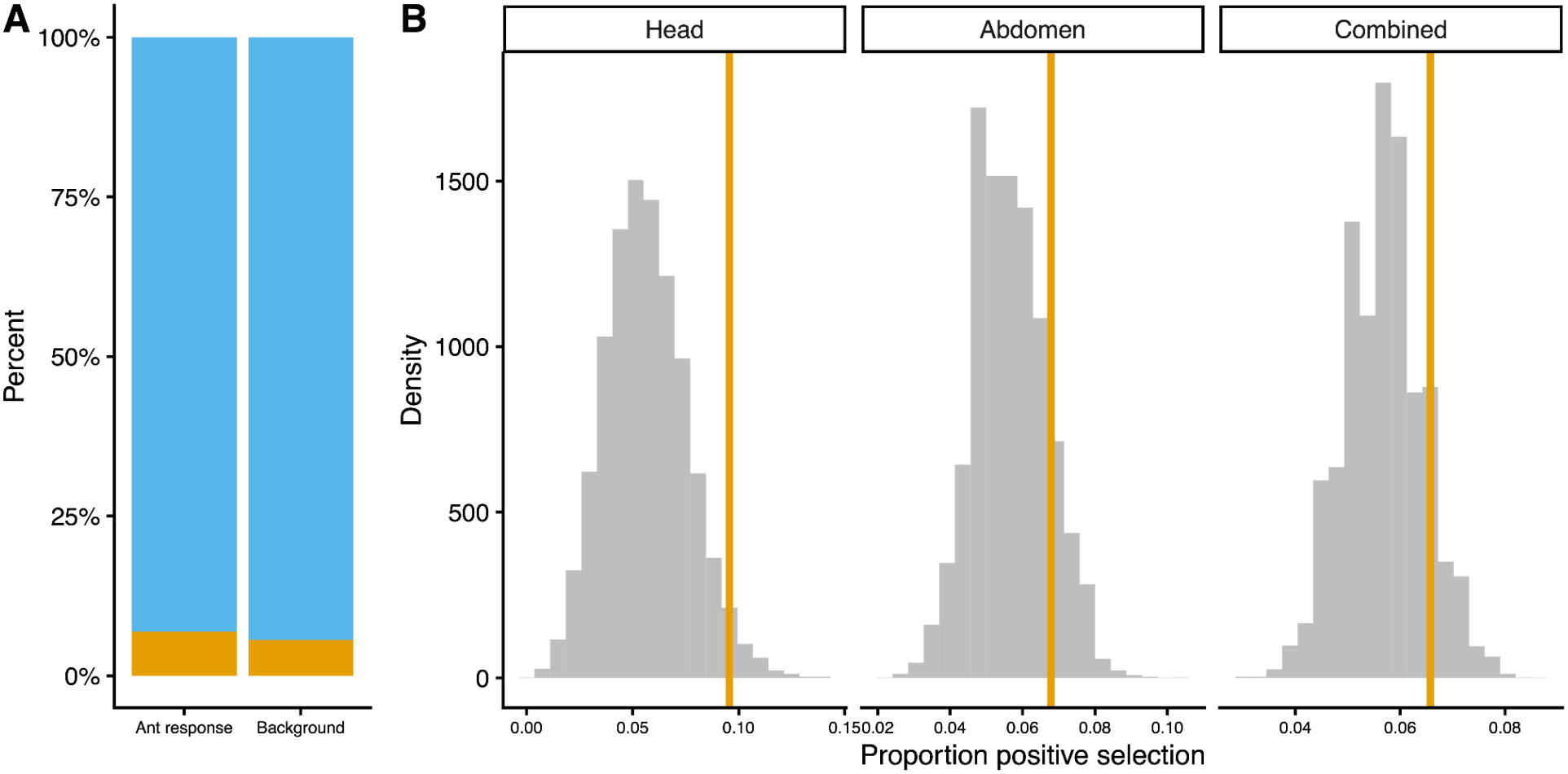
Limited evidence for positive selection in ant response genes. (A) Patterns of positive selection in gene families that contain ant response genes compared to background gene families. (C) Patterns of positive selection compared to bootstrapped values from background gene families for each tissue type.

**Supplemental Table 1:** Assemblies used in this study.

| Species | Assembly | Citation |
|---|---|---|
| Agriades orbitulus | GCA_964258695.1 | (Escuer et al., 2025) |
| Agriades optilete | GCA_964273475.1 | (Dincă et al., 2026) |
| Plebejus argus | GCA_905404155.2 | (Hayward et al., 2022) |
| Lysandra coridon | GCA_905220515.1 | (Vila et al., 2023) |
| Kretania trappi | GCA_964264435.1 | (Chittaro et al., 2025) |
| Cupido osiris | GCA_965112425.1 | (Sanchez et al., 2026) |
| Cupido minimus | GCA_965195375.1 |  |
| Leptotes pirithous | GCA_965112865.1 | (Vila et al., 2026) |
| Lampides boeticus | GCA_964656195.1 |  |
| Phengaris arion | GCA_963565745.1 | (Meredith et al., 2024) |
| Glaucopsyche alexis | GCA_905404095.1 | (Galisteo et al., 2021) |
| Celastrina argiolus | GCA_905187575.2 | (Hayward et al., 2021) |
| Satyrium pruni | GCA_964274205.1 | (Pohjoismaki et al., 2025) |
| Satyrium ilicis | GCA_965178345.1 |  |
| Satyrium curiosolus | GCA_046862725.1 | (MacDonald et al., 2025b, 2025a) |
| Callophyrs avis | GCA_965178315.1 |  |
| Eumaeus atala | GCA_017140195.1_ | (Robbins et al., 2021) |
| Calycopis cecrops | GCA_001625245.1 | (Cong et al., 2016) |
| Tomares ballus | GCA_965153325.1 | (Menchetti et al., 2026) |
| Laeosopis roboris | GCA_964417165.1 |  |
| Favonius quercus | GCA_964662265.1 |  |
| Lycaenia phlaeas | GCA_905333005.2 | (Lohse et al., 2021) |
| Lycaena helle | GCA_963853865.1 |  |

